# Inhibition of Super Enhancer-Associated Cofactors BRD4 and CDK7 Suppresses Cutaneous Squamous Cell Carcinoma Growth and Promotes Cellular Senescence and Apoptosis

**DOI:** 10.64898/2026.12.27.777026

**Authors:** Josefiina Haalisto, Pilvi Riihilä, Veli-Matti Kähäri, Liisa Nissinen

## Abstract

Cutaneous squamous cell carcinoma (CSCC) is the most common metastatic skin cancer. Patients with metastatic CSCC have a poor prognosis, with no targeted therapies available. In this study, we investigated the effects of the small molecule inhibitors THZ1 and JQ1, which target the super enhancer (SE)-associated cofactors CDK7 and BRD4, respectively inCSCC cells. Expression of CDK7 and BRD4 was detected in tumor cells in CSCC xenografts *in vivo*. Furthermore, analysis of single-cell RNA-sequencing data from CSCC confirmed the expression of BRD4 and CDK7 in epithelial cells *in vivo*. Treatment with THZ1 and JQ1 significantly suppressed the growth and viability of CSCC cells, p53-deficient HaCaT keratinocytes, and Ha-ras-transformed HaCaT cells, without affecting the viability of normal human epidermal keratinocytes, suggesting selective antitumor activity. Moreover, THZ1 and JQ1 markedly reduced the viability of metastatic UT-SCC7, and UT-SCC59A cells cultured in 3D conditions in Matrigel. RNA-sequencing and gene enrichment analyses of THZ1 and JQ1-treated CSCC cells revealed significant alterations in pathways associated with cellular senescence and apoptosis. Among the significantly regulated genes were *MAPK3* (ERK1), *MAPK13* (p38δ) and *MMP1*, *MMP2* and *MMP13*. Consistently, treatment with THZ1 and JQ1 reduced the protein levels of ERK1, p38δ and matrix metalloproteinases MMP-1, MMP-2, and MMP-13. Furthermore, inhibition of BRD4 and CDK7 induced cellular senescence and apoptosis in CSCC cells. Collectively, these findings demonstrate that targeting SE-associated cofactors with THZ1 and JQ1 suppresses CSCC cell growth and viability, accompanied by modulation of ERK1 and p38δ signaling and induction of apoptosis and cellular senescence. Our results identify BRD4 and CDK7 as promising therapeutic targets in locally advanced and metastatic CSCC.

## Introduction

Cutaneous squamous cell carcinoma (CSCC) is a keratinocyte-derived malignancy that predominantly develops as a consequence of chronic exposure to solar ultraviolet (UV) radiation. UV-induced DNA damage promotes the accumulation of genetic mutations in epidermal keratinocytes, ultimately leading to their malignant transformation [1]. Other major risk factors for CSCC development and progression include chronic inflammation, immunosuppression, and chronic dermal ulcers [1]. Although most primary CSCCs can be successfully treated by surgical excision, approximately 3–5% of cases develop metastases [2], making CSCC the most common skin cancer with metastatic potential worldwide [3]. Early identification and diagnosis of primary CSCCs at high risk of metastasis are therefore critical for improving patient outcomes, particularly as because half of metastatic cases develop metastases within six months of the initial primary CSCC diagnosis [2].

Actinic keratosis (AK), a precursor lesion of CSCC, is associated with UVB-induced mutations and inactivation of the *TP53* tumor suppressor gene. Loss of p53 function disrupts cell cycle regulation and promotes malignant transformation of epidermal keratinocytes. Additional genetic alterations implicated in CSCC development include mutations in *NOTCH1*, *NOTCH2*, *HRAS* and *EGFR*, which are involved in the regulation of keratinocyte differentiation and proliferation [4–7]. AK lesions may progress to CSCC *in situ* (CSCCIS) and subsequently to invasive CSCC, which can eventually metastasize [1]. These observations highlight the need for further investigation into the molecular mechanisms underlying CSCC progression, particularly given the limited availability of effective targeted therapies for metastatic CSCC (mCSCC), and the lack of established molecular markers that reliably predict metastatic risk and patient prognosis [1].

Super enhancers (SEs) are large regulatory genomic regions comprising clusters of enhancers that are densely occupied by transcription factors, mediator complexes, chromatin regulators, transcriptional cofactors, and histone modification-associated proteins [8]. In cancer cells, SEs can arise through genomic alterations, including nucleotide insertions and deletions, chromosomal rearrangements, and translocations. These regulatory elements can drive aberrantly high expression of oncogenes, thereby promoting tumor initiation and progression [9]. In addition, SE-associated genomic are frequently affected by somatic mutations, suggesting their involvement in tumorigenesis and highlighting their importance as potential therapeutic targets in cancer [10].

SE-associated cofactors bromodomain-containing protein 4 (BRD4) and cyclin-dependent kinase 7 (CDK7) are key regulators of SE-driven oncogenic transcription [9]. BRD4, a member of the bromodomain and extra-terminal (BET) protein family, binds acetylated histones and facilitates transcriptional activation of oncogenes [11]. Beyond its chromatin-binding function, BRD4 has been reported to exhibit intrinsic kinase activity directly phosphorylating serine 2 (Ser2) residues within the carboxyl-terminal domain (CTD) of RNA polymerase II [12]. CDK7, a component of the general transcription factor TFIIH, regulates both transcription and cell cycle progression by phosphorylating serine residues 2, 5, and 7 within the CTD of RNA polymerase II subunit RPB1, thereby contributing to transcription initiation and elongation [13–15].

In this study, we investigated the therapeutic potential of targeting SE-associated cofactors BRD4 and CDK7 in CSCC using the small molecule inhibitors JQ1 and THZ1, respectively. Treatment with either inhibitor significantly suppressed CSCC cell growth, accompanied by modulation of ERK1 and p38δ signaling pathways and induction of apoptosis. These findings identify BRD4 and CDK7 as promising molecular targets for suppressing CSCC growth. Furthermore, our results provide a rationale for further evaluating of SE-associated cofactor inhibitors in relevant *in vitro* and *in vivo* models to support the development of novel therapeutic strategies for locally advanced and metastatic CSCC.

## Materials and Methods

### Ethical Aspects

The CSCC cell lines were established from primary tumor specimens obtained during surgical resection at Turku University Hospital. Written informed consent was obtained from all patients prior to surgery. The study was conducted with the approval of the Ethics Committee of Turku University Hospital and in accordance with the principles of the Declaration of Helsinki (187/2006). The experiments with mice were approved by the National Animal Test Review Board of the Government of the Region of Southern Finland (ESAVI15107/2020) and performed in accordance with institutional guidelines.

### Cell Cultures

Patient-derived human CSCC cell lines (n=8) were established from surgically removed CSCC tumors [16]. Five cell lines (UT-SCC12A, UT-SCC91, UT-SCC105, UT-SCC111, and UT-SCC118), were derived from primary non-metastatic CSCCs (non-mCSCC), whereas three (UT-SCC7, UT-SCC59A and UT-SCC115) originated from metastatic SCCs (mCSCCs) [17]. The cell lines were authenticated by short tandem repeat (STR) DNA profiling [16]. Normal human epidermal keratinocytes (NHEKs, adult pooled; PromoCell, Heidelberg, Germany) were cultured as previously described [17]. The spontaneously immortalized, p53-deficient human epidermal keratinocyte cell line HaCaT and two HaCaT-derived Ha-ras-transformed cell lines, A5 and II-4, were used as *in vitro* models representing different stages of CSCC progression [18]. These cell lines were kindly provided by Dr. Norbert E. Fusenig (The German Cancer Research Center, Heidelberg, Germany). The A5 cell line is benign tumorigenic, and II-4 forms invasive tumors [18,19]. All cell lines were cultured maintained as previously described [20]. The small molecule inhibitors JQ1 (HY-13030) and THZ1 (HY-80013) were purchased from MedChemExpress (Monmouth Junction, NJ, USA). Dimethyl sulfoxide (DMSO) was used as the vehicle control.

### Human CSCC Xenografts

Human CSCC xenografts were established, as previously described [20]. Briefly, UT-SCC91 cells (7×10^6^ cells) were injected subcutaneously into the dorsal skin of female severe combined immunodeficiency (SCID/SCID) mice (CB17/Icr-Prkdcscid/IcrIcoCrl; Charles River Laboratories, Wilmington, MA, USA). Tumor development was monitored, and xenograft tumors were harvested 16 days after cell inoculation.

### Immunohistochemistry

CSCC xenograft tumors were immunostained using rabbit monoclonal antibodies against BRD4 (ab128874) and CDK7 (ab256787) (both from Abcam, Cambridge, UK). Immunohistochemical stainings were performed as previously described [20]. For negative controls, the primary antibodies were omitted and replaced with phosphate-buffered saline (PBS).

### Western blotting

For western blot analysis, CSCC cells were treated with THZ1 (100 nM) or JQ1 (5 µM). Protein samples were fractionated by electrophoresis on 7.5–14% SDS-polyacrylamide gels and transferred onto nitrocellulose membranes (Amersham Biosciences, Piscataway, NJ, USA), as previously described [20]. The expression of BRD4 and CDK7 in CSCC cells was determined in total cell lysates by western blot analysis using rabbit monoclonal anti-BRD4 (ab128874; Abcam) and anti-CDK7 (ab256787; Abcam) antibodies. The production of matrix metalloproteinases (MMPs) by CSCC cells was analyzed in conditioned media using mouse monoclonal anti-MMP1 (MAB3307, Merck Millipore, Temecula, CA, USA), rabbit polyclonal anti-MMP2 (HPA001939; Sigma-Aldrich, St. Louis, MO, USA) and mouse monoclonal anti-MMP13 (MAB3321, Merck Millipore) antibodies. Total cell lysates were also analyzed using antibodies against RNA polymerase II phosphorylated at serine 2 and serine 5 (A300-654A-T and A304-408A-T, respectively; Bethyl Laboratories), RNA polymerase II phosphorylated at serine 7 (04-1570, Merck Millipore), total RNA polymerase II (A300-653A-T, Bethyl laboratories, Montgomery, TX, USA), phosphorylated p38 MAPK (Thr180/Tyr182, 9211, Cell Signaling Technology, Beverly, MA, USA), p38δ/SAPK4 (Santa Cruz Biotechnology, Santa Cruz, CA, USA), total p38 MAPK (9212, Cell Signaling Technology), phosphorylated protein kinase B (Akt), phosphorylated extracellular signal-regulated kinase (ERK)-1/2, total ERK1/2 (9271S, 9101, and 9102, respectively; all from Cell Signaling Technology), total Akt (sc-1618, Santa Cruz Biotechnology), and p21 (554262, BD Pharmingen, San Diego, USA). β-actin (A1978; Sigma-Aldrich) and tissue inhibitor of metalloproteinases-1 (TIMP-1) (MAB3300; Merck Millipore) antibodies were used as sample controls for cell lysates and conditioned media, respectively.

### GEO dataset analyses

Gene Expression Omnibus (GEO) database (http://www.ncbi.nlm.nih.gov/geo/) was utilized to investigate the expression of BRD4 and CDK7 in CSCCs *in vivo*. The publicly available GEO dataset GSE139505 [21] was analyzed to compare the expression of BRD4 and CDK7 between CSCC (n = 9) and normal skin (n = 7) samples investigated. In addition, the dataset GSE42677 [22] comprising samples of CSCC *in situ* (CSSCIS) (n = 5), AK (n = 5) and normal skin (n = 10) was analyzed. Differential gene expression was assessed using the GEO2R online analysis tool.

### Single-cell RNA-sequencing analysis

The single-cell RNA-sequencing dataset (GSE193304) [23] was obtained from the Gene Expression Omnibus (GEO) database. The data were normalized using the LogNormalize method with a scaling factor of 10,000 in Bioconductor package Seurat (version 5) [24] implemented in Chipster [25]. The dataset was converted into expression matrix files using Seurat (version 5). The resulting expression matrix was normalized as described above, followed by cell clustering using Seurat, (version 5) implemented in Chipster [25]. Cell type annotation was performed in Chipster using SingleR [26] with the Human Primary Cell Atlas as CellDex reference. The percentage of cells expressing each marker and the average expression level of each marker within individual cell clusters were extracted from the Seurat object using Chipster.

### Cell growth

For cell growth assays, CSCC cells were treated with THZ1 (20, 50, or 100 nM) or JQ1 (1, 2.5, and 5 µM) in serum-free DMEM (0% FBS) for the indicated time periods. DMSO was used as the vehicle control. Cell growth was monitored using the Incucyte® S3 live-cell imaging device (Sartorius; Essen Bioscience, Ann Arbor, MI, USA). After three days, the culture medium was replaced with fresh serum-free DMEM containing either DMSO or the corresponding inhibitor, and live-cell maging was continued. Cell growth was quantified by measuring cell confluence (n=4-8).

### Cell viability

For cell viability assays, CSCC cells, NHEKs, and HaCaT cells were treated with THZ1 (20, 50, and 100 nM) and JQ1 (1, 2.5, and 5 µM) in serum-free DMEM (0% FBS). Cell viability was assessed using the Cell Counting Kit-8 (CCK-8, CK04-13, Dojindo Laboratories, Kumamoto, Japan), and absorbance was measured at 450 nm (n=7-8). For viability assays in Matrigel, cells were embedded in Matrigel (4 mg/ml) containing either THZ1 (100 nM) or JQ1 (5 µM) and seeded directly into the wells. The Matrigel was allowed to polymerize at 37 °C for 2 hours. Following polymerization, serum-free DMEM containing DMSO (control), THZ1 (100 nM) or JQ1 (5 µM) was added to the Matrigel layer. Cell viability was subsequently determined using the CCK-8 assay (n=8).

### RNA-Sequencing

Bulk RNA-sequencing (RNA-seq) was performed on pooled samples comprising eight CSCC cell lines (UT-SCC12A, UT-SCC91, UT-SCC105, UT-SCC111, UT-SCC118, UT-SCC7, UT-SCC59A and UT-SCC115) following treatment with THZ1 (100 nM) and JQ1 (5 µM) for 48 hours. RNA-seq was performed using the Illumina Novaseq 6000 platform with paired-end sequencing chemistry with 2×150 bp read length (Illumina, San Diego, CA) at the Finnish Functional Genomics Centre, University of Turku, Åbo Akademi University, and Biocenter Finland. All samples yielded at least 50 M reads. Fastq files originating from the same sample were merged to generate a single pair one fastq files per sample. Before pooling the reads, the quality of all sequencing reads was assessed using FastQC (v.0.11.8) to ensure consistent read quality. Sequencing reads were aligned to the human reference genome GRCh38 (hg38) using Rsubread (v.2.6.4). Read counts were normalized using the Bioconductor package (v.3.13) edgeR (v.3.34.1). Differential expression (DE) analysis was performed using Bioconductor (v.3.13) ROTS (v.1.20.0). Genes with log2 fold change 2 and adjusted p < 0.05 were considered significantly differentially expressed. Heatmaps were generated using Morpheus (https://software.broadinstitute.org/morpheus, last accessed August 25, 2025). Gene enrichment analyses were performed using the DAVID database to identify significantly regulated Gene ontology (GO) terms and Kyoto Encyclopedia of Genes and Genome (KEGG) pathways [27]. Interaction networks involving genes associated with enriched GO terms and KEGG pathways were analyzed using protein–protein functional interaction data from the STRING database (https://string-db.org, last accessed August 7, 2024). The RNA-seq data have been deposited in the Gene Expression Omnibus database (GEO, NCBI) under accession number GSE349510.

### Real-time quantitative PCR

Total RNA was isolated, and the mRNA expression levels of *MMP1*, *MMP2*, *MMP13*, *MAPK13* (p38δ) were quantified by qRT-PCR using gene-specific primers, as previously described [28,29]. The mRNA levels of *MMP1*, *MMP2*, *MMP13* and *MAPK13* were normalized to β-actin mRNA levels (n=2-3) [20].

### Mapping of super enhancers

The dbSUPER database (https://www.asntech.org/dbsuper) was used to identify super enhancer (SE) regions associated with the MMP gene locus (*MMP1* and *MMP13*), and the *MMP2*, *MAPK3*, and *MAPK13* genes [30]. H3K27ac chromatin immunoprecipitation sequencing (ChIP-seq) data from CSCC tissue (GEO accession: GSM5113884) were retrieved from the GEO database. Histone H3 lysine 27 acetylation (H3K27ac) profiles at the selected genomic regions were visualized using the NCBI Genome Data Viewer with the human reference genome assembly GRCh38.

### Senescence-associated β-galactosidase staining

Senescence-associated β-galactosidase (SA-β-gal) staining was performed with Senescence Cells Histochemical Staining Kit, (CS0030, Sigma-Aldrich). Two metastatic CSCC cell lines, UT-SCC7 and UT-SCC59A, were used for analyses. Cells were treated with THZ1 (100 nM) or JQ1 (5 µM) in serum-free medium for 48 hours, followed by assessment of SA-β-gal activity. The staining time ranged from 6 to 18 hours to achieve optimal staining intensity. Stained cells were imaged using an EVOS M5000 imaging system (Thermo Fisher Scientific) equipped with a 10× objective lens. Four representative images were acquired from each of four parallel samples (n=4). SA-β-gal staining intensity was evaluated semiquantitatively using a four-point scale ranging from low + (lowest intensity) to ++++ (highest intensity). To minimize observer bias, samples were coded prior to analysis, and scoring was performed in a blinded manner. Statistical significance was assessed using Fisher’s exact test by comparing the proportions of samples with low (+ or ++) versus those with high staining intensity (+++ or ++++).

### Apoptosis assays

Apoptosis in CSCC cells following treatment with THZ1 and JQ1 was assessed using Incucyte Caspase 3/7 Green Dye (Sartorius, Göttingen, Germany) at a dilution 1:1000. Apoptotic cells were monitored using the Incucyte® S3 live-cell imaging system (Sartorius; Essen Bioscience, Ann Arbor, MI, USA), which enables fluorescent detection of caspase-3/7-positive apoptotic cells and simultaneous label-free monitoring of cell confluence. Apoptotic activity was quantified by normalizing the number of caspase-3/7 positive cells to cell confluence (n=7-8). In a separate assay, CSCC cells were treated with THZ1 (100 nM) or JQ1 (5 µM) for 6 hours (n=3) or 24 hours (n=4) and apoptotic cells were detected with *In situ* Cell Death Detection Kit (Roche), as previously described [20]. TUNEL-positive cells were counted in 4-6 parallel images per well acquired using 20× objective. The number of TUNEL-positive cells was normalized to the total cell number determined by nuclear staining with Hoechst 33342 (Invitrogen).

### Statistical analysis

For functional assays, statistical significance was assessed using two-tailed unpaired Student’s t-test. The Fisher’s exact test was used to compare β-galactosidase staining intensities, with samples scored as + or ++ compared against those scored as +++ or ++++. *P* < 0.05 was considered to indicate statistical significance.

## Results

### BRD4 and CDK7 are expressed by CSCC cells and RNA polymerase II phosphorylation is inhibited by JQ1 and THZ1

To determine the *in vivo* expression of SE-associated cofactors BRD4 (Fig 1A) and CDK7 (Fig 1B) immunohistochemical staining was performed on CSCC xenograft tumors. Nuclear staining for BRD4 and CDK7 was detected in CSCC cells at the invading edge of xenograft tumors (Fig 1A, B). Protein expression of BRD4 and CDK7 was also observed in CSCC cells in culture (Fig 1C and S1 Fig). Additionally, treatment with THZ1 and JQ1 markedly reduced phosphorylation of RNA polymerase II serine 2, serine 5 and serine 7 residues confirming the function of these inhibitors of CDK7 and BRD4 (Fig 1C and S1 Fig).

**Fig 1.**
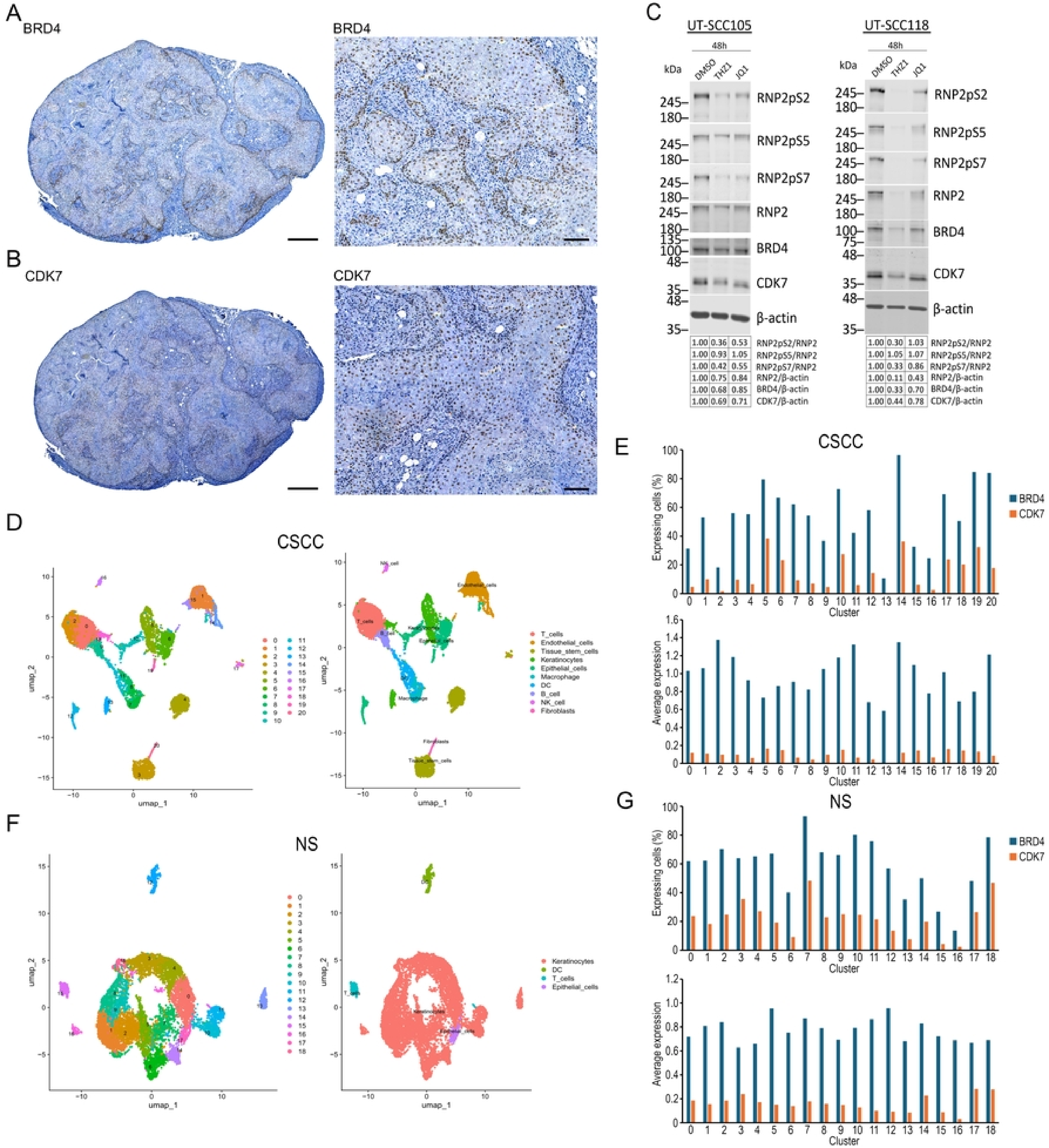
**Super enhancer cofactors BRD4 and CDK7 are expressed by CSCC cells and RNA polymerase II serine phosphorylation is inhibited by THZ1 and JQ1**. (A, B) CSCC cells (UT-SCC91) cells (7×10^6^ cells) were injected subcutaneously into the dorsal skin of SCID mice, and xenograft tumors were harvested 16 days later. Expression of BRD4 (A) and CDK7 (B) *in vivo* was examined by immunohistochemical staining of CSCC xenograft tissues. Scale bars: 600 µm (left panels), and 100 µm (right panels). (C) CSCC cells (UT-SCC105 and UT-SCC118) were treated with THZ1 (100 nM) or JQ1 (5 µM) for 48 hours and analyzed by western blotting for the levels of BRD4, CDK7, phosphorylation of RNA polymerase II serine 2 (RNP2pS2), serine 5 (RNP2pS5) and serine 7 (RNP2pS7) and total RNA polymerase II (RNP2). β-actin was used as a sample control. Single-cell RNA-sequencing dataset of CSCC (D, E) GSM5788502 and normal skin (NS) (F, G) GSM5788503 from Gene Expression Omnibus database was converted to expression matrix files by Seurat, version 5. The expression matrix of the tumor sample with the highest number of analyzed cells was normalized and clustered using Seurat, version 5, implemented in Chipster. Annotation was performed in Chipster using SingleR and human primary cell atlas as CellDex reference. (E, G) Upper panel: percentage of cells expressing mRNAs for BRD4 and CDK7 in each cluster. Lower panel: average expression of the same genes in each cluster.

### BRD4 and CDK7 expression in CSCC *in vivo*

BRD4 and CDK7 expression was also studied *in vivo* at mRNA level in CSCC tumor samples (Table S1). No significant regulation of expression of BRD4 was detected in CSCC, CSCCIS and AK compared to normal skin, and expression of CDK7 was found to be significantly upregulated in CSCC compared to normal skin, although it was not significantly regulated in other comparisons (Table S1). Furthermore, single-cell RNA-seq data analysis from CSCC [23] revealed BRD4 mRNA expression in several cell types, including epithelial cells (cluster 10) and fibroblasts (cluster 20) (Fig 1D, E). CDK7 was expressed at lower level in CSCC, and was detected in various cell types, including epithelial cells (clusters 6 and 10) (Fig 1D, E). Analysis of normal skin single-cell RNA-seq data [23] revealed BRD4 and CDK7 mRNA expression in keratinocytes (Fig 1F, G).

### THZ1 and JQ1 suppress CSCC cell growth and viability

The dose-dependent effects of THZ1 and JQ1 on CSCC cells were investigated using cell growth and viability assays. The maximum concentrations of the inhibitors were selected based on previous studies [13,31,32]. Treatment with THZ1 and JQ1 resulted in a significant, dose-dependent reduction in the growth of both primary non-mCSCC and mCSCC cells (Fig 2A, B; S2 and S3 Figs). Similarly, THZ1 and JQ1 significantly suppressed the viability of both non-mCSCC and mCSCC cells (Fig 2C, D; S2 and S3 Figs). Moreover, THZ1 and JQ1 markedly reduced the viability of metastatic UT-SCC7 and UT-SCC59A cells cultured in 3D conditions in Matrigel (Fig 2E).

**Fig 2.**
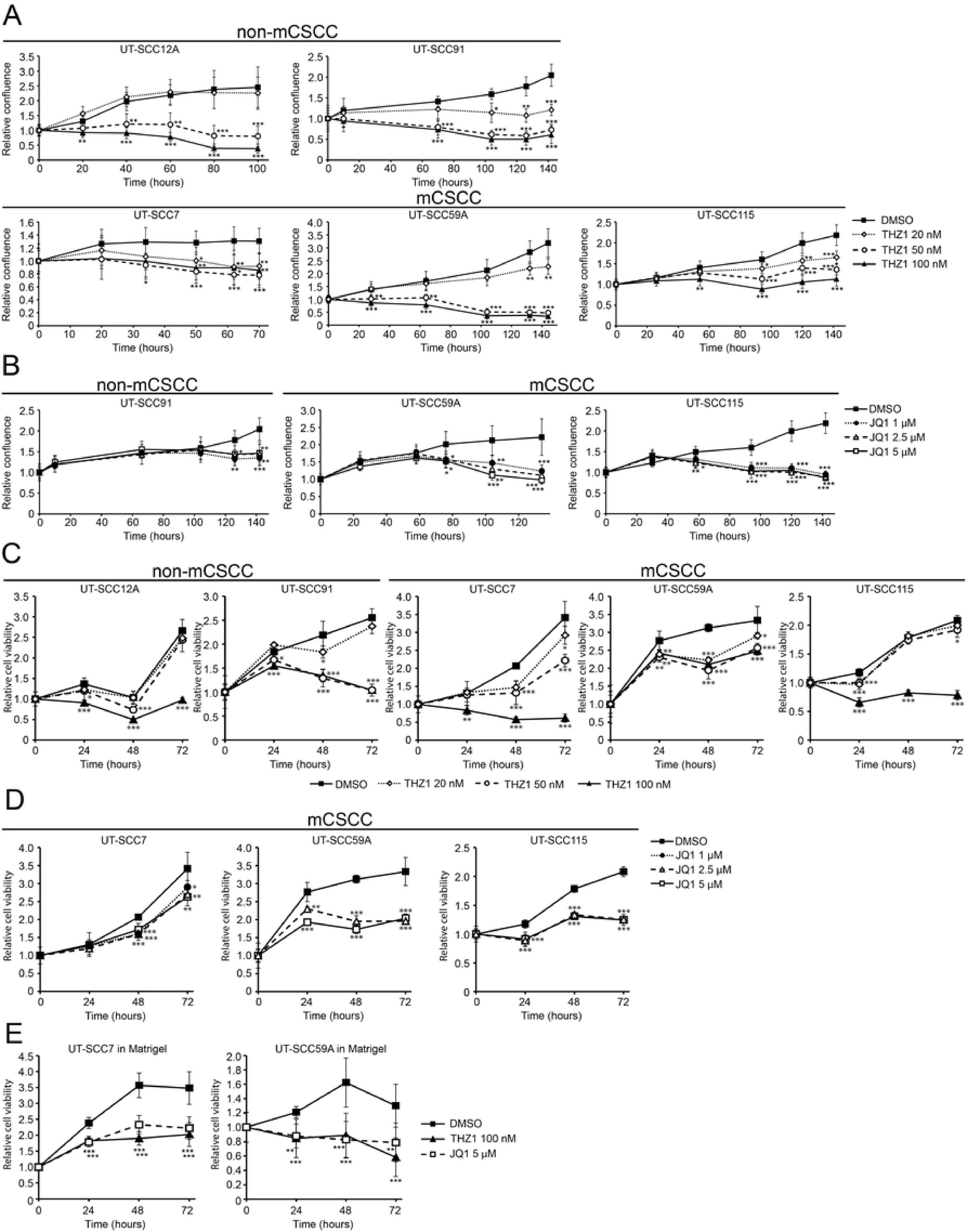
THZ1 and JQ1 significantly inhibit CSCC cell growth and viability. Growth (A, B) and viability (C, D) of non-metastatic (non-mCSCC) and metastatic (mCSCC) CSCC cell lines cultured in monolayer were assessed following treatment with THZ1 and JQ1 using IncuCyte® S3 device (n=4–8) and Cell Counting Kit-8 assay (n=8). (E) The viability of CSCC cells cultured in 3D Matrigel and treated with THZ1 or JQ1 was determined using the Cell Counting Kit-8 assay (n=8). Data are expressed as mean ± SD. Statistical significance was determined with two-tailed unpaired Student’s t-test; \**P* < 0.05; \*\**P* < 0.01, \*\*\**P* < 0.001.

### THZ1 and JQ1 reduce the viability of p53-deficient transformed keratinocytes but not normal epidermal keratinocytes

To assess the selectivity of THZ1 and JQ1, their effects on the viability of normal human epidermal keratinocytes (NHEKs) were investigated (Fig 3A). Interestingly, neither THZ1 nor JQ1 affected on NHEK viability compared with DMSO-treated controls, suggesting selective effects of these inhibitors (Fig 3A). To further investigate the effects of THZ1 and JQ1 on keratinocyte transformation and tumor progression, cell viability was assessed in the immortalized, p53-mutated non-tumorigenic human keratinocyte cell line HaCaT and its Ha-ras-transformed derivatives A5 and II-4. These cell lines represent an *in vitro* model of different stages of CSCC progression [18,19]. Specifically, A5 is a benign tumorigenic derivative of HaCaT, whereas II-4 forms invasive malignant tumors *in vivo*. Notably, treatment with either THZ1 or JQ1 resulted in a significant reduction in the viability of HaCaT, A5 and II-4 cells (Fig 3B).

**Fig 3.**
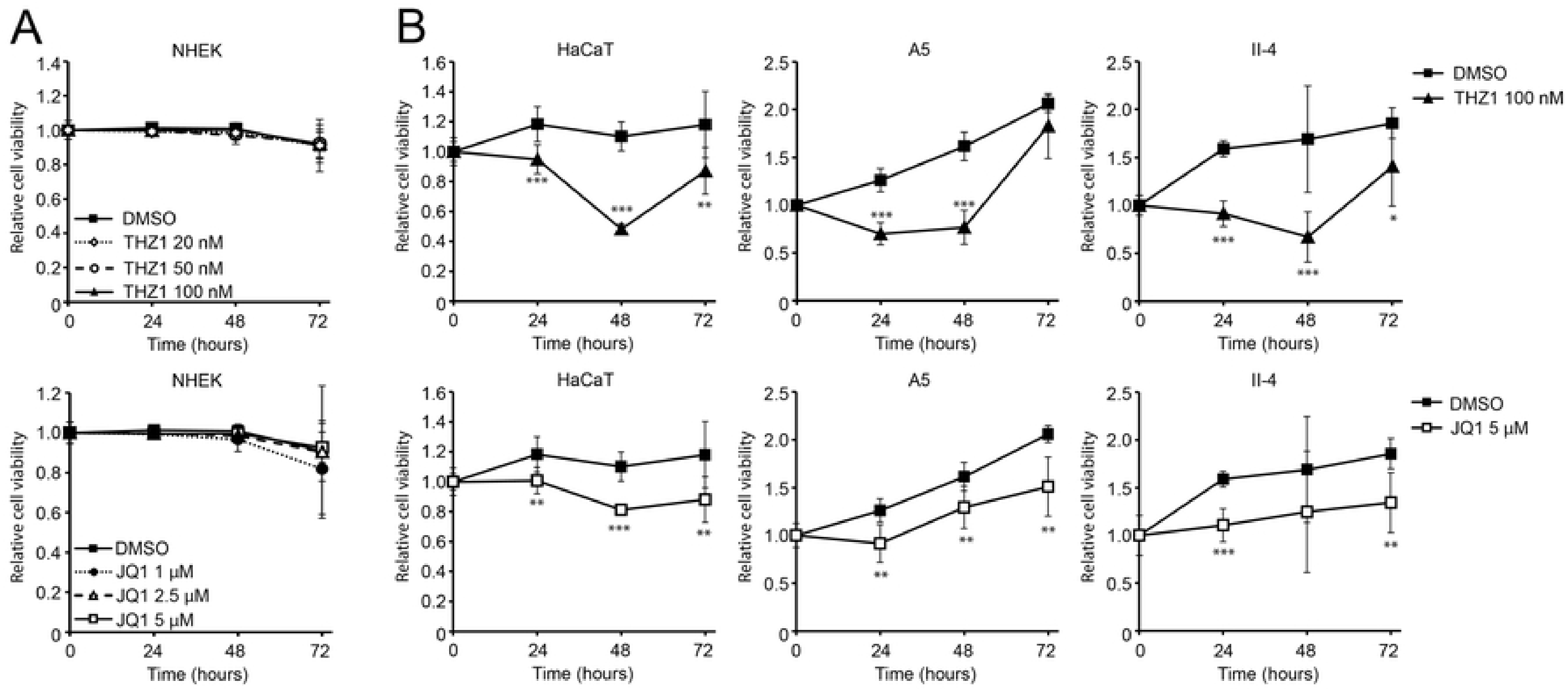
THZ1 and JQ1 do not affect normal human epidermal keratinocytes but reduce the viability of transformed keratinocytes. Normal human epidermal keratinocytes (NHEKs) (A), HaCaT and Ha-ras-transformed tumorigenic HaCaT cell lines A5 and II-4 (B) were treated with THZ1 or JQ1, and cell viability was assessed using the Cell Counting Kit-8, (n=7–8). Data are expressed as mean ± SD. Statistical significance was determined with two-tailed unpaired Student’s t-test; \**P* < 0.05; \*\**P* < 0.01, \*\*\**P* < 0.001.

### Alteration in the gene expression profile in CSCC cells following treatment with THZ1 or JQ1

To investigate the molecular mechanism underlying the effects of THZ1 and JQ1, RNA-seq was performed on CSCC cell lines treated with THZ1 (100 nM) or JQ1 (5 µM) (Fig 4A–D). Gene enrichment analysis revealed that treatment with THZ1 (100 nM) (Fig 4A) and JQ1 (5 µM) (Fig 4B) significantly altered several KEGG pathways, including *Apoptosis*, *MAPK signaling pathway*, *Cellular senescence* and *p53 signaling pathway*. In addition, JQ1 treatment significantly regulated the GO term *Collagen degradation*. Among the genes significantly downregulated following treatment with THZ1 and JQ1 were several genes associated with cell growth and viability; *MAPK3* (ERK1), *MAPK13* (p38δ), *MMP1*, *MMP2* and *MMP13* (S4 and S5 Figs). To further characterize the affected biological processes, interaction networks for genes associated with the enriched GO terms and KEGG pathways were generated using functional interaction data from the STRING database (S6 and S7 Figs). The most significantly downregulated protein-coding genes following THZ1 and JQ1 treatment are presented as heatmaps (Fig 4C, D). Notably, *MMP13* was among the most strongly downregulated genes in CSCC cells treated with either THZ1 or JQ1 (Fig 4C, D).

**Fig 4.**
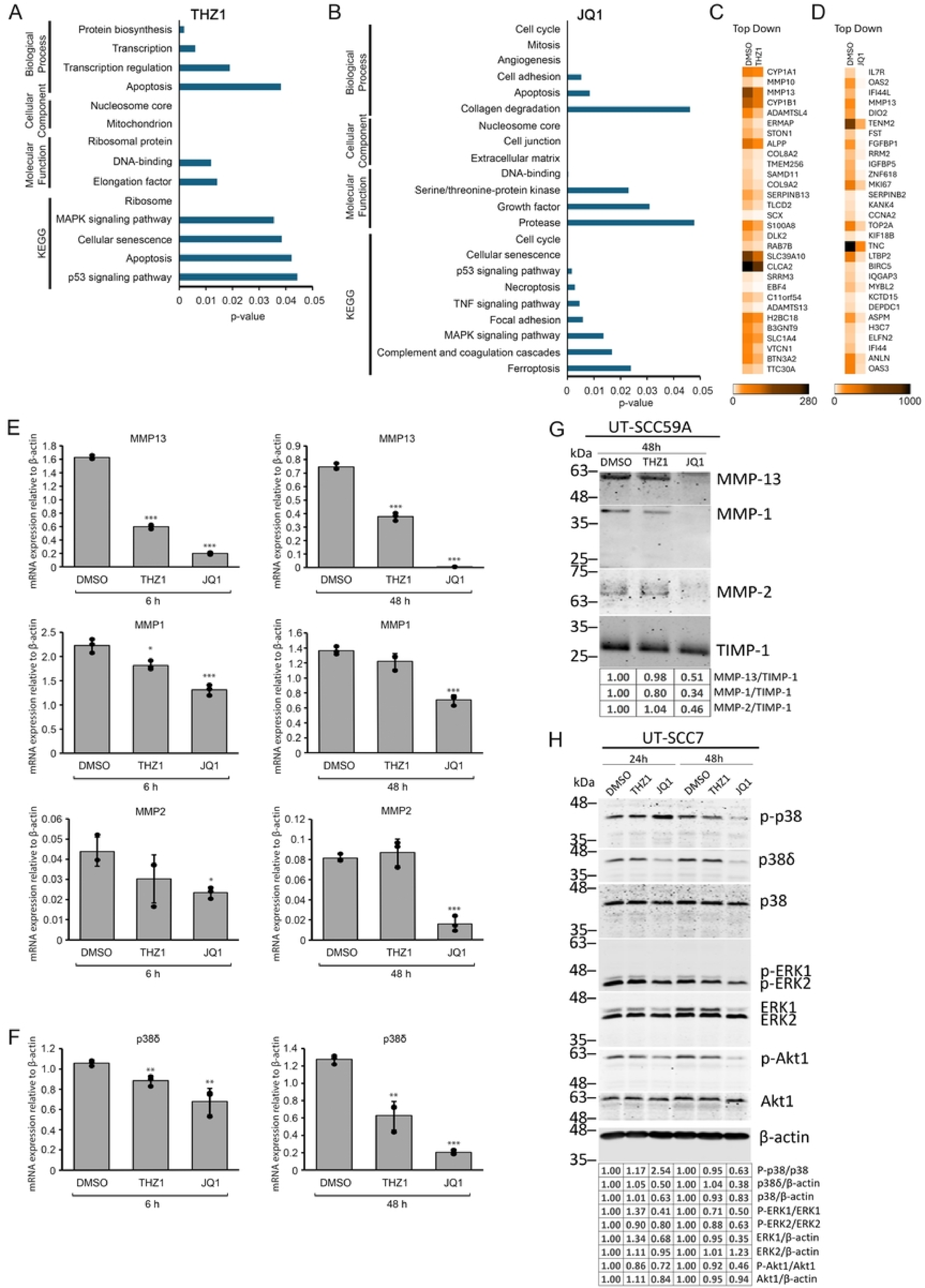
THZ1 and JQ1 alter gene expression profiles and signaling pathways in CSCC cells. (A–D) CSCC cell lines (n=8) were treated with THZ1 (100 nM) or JQ1 (5 µM) for 48 hours followed by RNA-sequencing. (A, B) Summary of Gene Ontology (GO) terms and KEGG pathways significantly enriched among differentially expressed genes following THZ1 and JQ1 treatment (*P* < 0.05, log2 FC 2). (C, D) Heatmaps showing the top downregulated mRNAs after treatment with THZ1 (C) and JQ1 (D). (E) Expression levels of *MMP1* and *MMP2* (UT-SCC59A)*, MMP13* (UT-SCC12A) and *MAPK13* (p38δ) (UT-SCC12A) (F) mRNA levels were determined with qRT-PCR after treatment with THZ1 (100 nM) and JQ1 (5 µM) for 6 or 48 hours. (G) CSCC cells were treated with THZ1 and JQ1 and the levels of MMP-1, MMP-2 and MMP-13 in conditioned media were determined by western blotting. TIMP-1 was used as a sample control. (H) The expression and phosphorylation of signaling proteins in CSCC cell lysates were analyzed by western blotting at 24 hours and 48 hours after treatment with THZ1 (100 nM) or JQ1 (5 µM). β-actin was used as a sample control.

### THZ1 and JQ1 decrease the expression of MMP-1, MMP-2, MMP-13, ERK1 and p38δ in CSCC cells

To validate the RNA-seq findings, qRT-PCR was performed using RNAs isolated from CSCC cells treated with THZ1 and JQ1 (Fig 4E, F). THZ1 and JQ1 significantly reduced the expression of MMP1, MMP2, MMP13 (Fig 4E and S8–S10 Figs) and p38δ (Fig 4F and S11 Fig) in CSCC cells. Notably, significant inhibition of MMP1, MMP2, MMP13 and p38δ was detected as early as 6 hours after treatment with THZ1 and JQ1 (Fig 4E, F; S8–S11 Figs). The effects of THZ1 and JQ1 on MMPs and cell signaling molecules were further examined at the protein level by western blot analysis (Fig 4G, H; S12 and S13 Figs). Treatment with JQ1 decreased MMP-1, MMP-2 and MMP-13 protein expression (Fig 4G and S12 Fig), as well as the expression of p38δ and ERK1 in CSCC cells (Fig 4H and S13 Fig). Additionally, the phosphorylation of p38 and ERK1 was decreased in THZ1 and JQ1 treated CSCC cells (Fig 4H and S13 Fig). Furthermore, JQ1 treatment reduced the phosphorylation of Akt1 in CSCC cells (Fig 4H and S13 Fig).

### SEs are associated with the genomic regions of *MMP2*, *MAPK3*, *MAPK13*, *MMP1*, and *MMP13*

As the expression of p38δ, ERK1, MMP-2, MMP-1, and MMP-13 was shown to be regulated by THZ1 and JQ1, the presence of SEs in the genomic regions of their corresponding genes was investigated. The dbSUPER database was used to identify SEs associated with the selected genomic regions. Interestingly, SEs were identified in association with the *MMP2*, *MAPK3*, and *MAPK13* genes (S14 Fig). Furthermore, the MMP gene locus located at chromosome 11q22.3, previously shown to be transcriptionally activated by UVB irradiation [33,34], was also found to contain identified SEs (S14 Fig). Furthermore, histone acetylation analysis of CSCC revealed active chromatin regions associated with the investigated genomic regions (S14 Fig). Together, these findings suggest that *MMP2*, *MAPK3*, *MAPK13*, *MMP1*, and *MMP13* may be subject to SE-mediated transcriptional regulation.

### THZ1 and JQ1 promote senescence in CSCC cells

RNA-seq analysis revealed significant enrichment of genes associated with the KEGG pathway *Cellular senescence* following treatment of CSCC cells with THZ1 or JQ1. Among the upregulated genes there was *CDKN1A* (p21). Based on these findings, the effects of THZ1 and JQ1 on CSCC cellular senescence were further investigated using senescence-associated β-galactosidase (SA-β-gal) staining. Treatment with either JQ1 or THZ1 increased SA-β-gal staining in CSCC cells (Fig 5A, B; S15 Fig). A statistically significant increase in SA-β-gal staining was observed in UT-SCC59A cells following JQ1 treatment (Fig 5A) (*P*=0.0091). In addition, JQ1 treatment increased the expression of the senescence-associated marker p21, which was elevated in UT-SCC7 and UT-SCC115 cells (Fig 5C).

**Fig 5.**
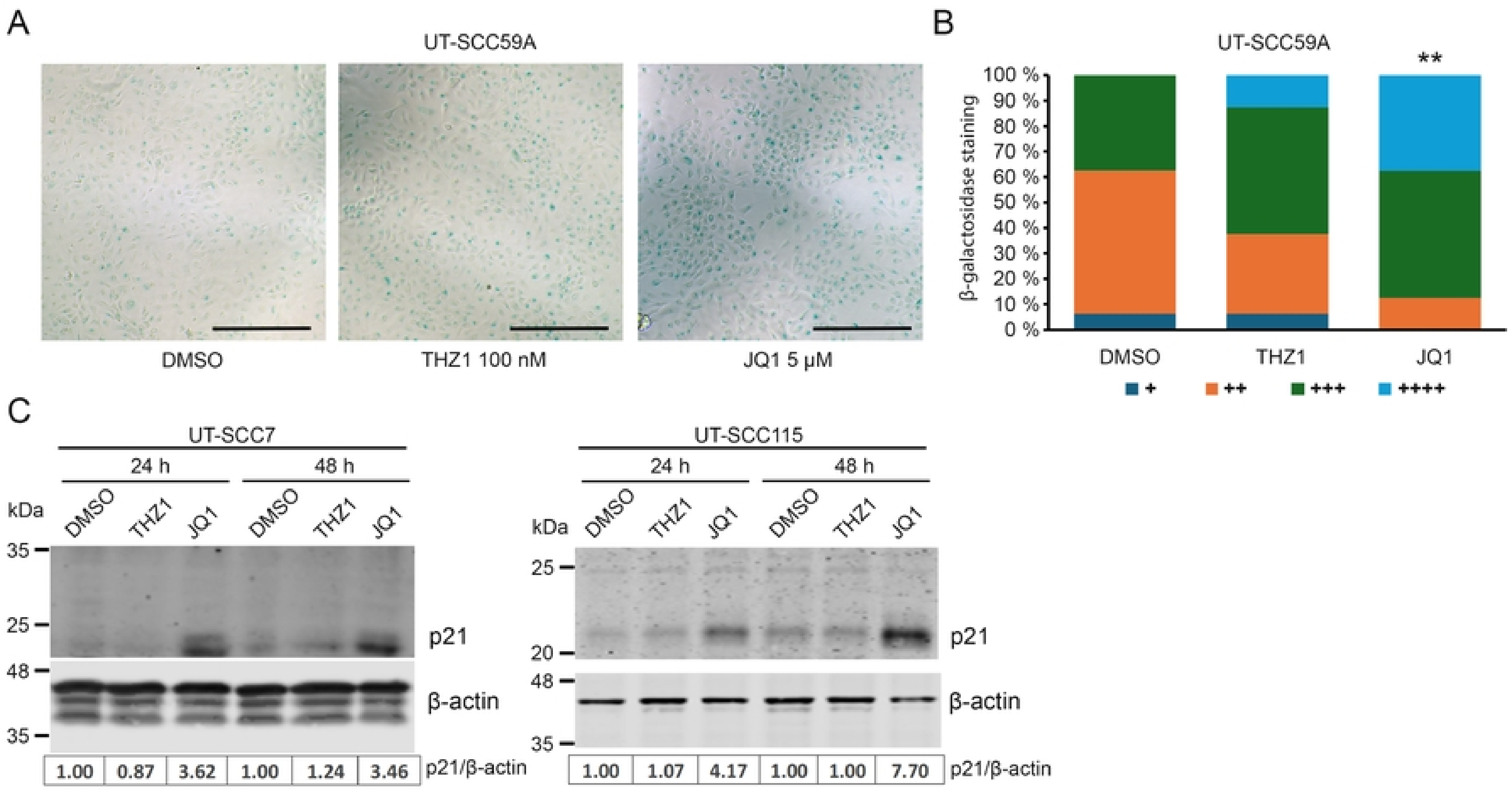
**THZ1 and JQ1 promote cellular senescence in CSCC cells.**CSCC cells were treated with super enhancer inhibitors THZ1 (100 nM) and JQ1 (5 µM) for 48 hours followed by senescence-associated β-galactosidase staining (A, B). (A) Representative images after β-galactosidase staining are shown (scale bar=450 µm). (B) Samples were coded prior to analysis and semiquantitative analysis of staining was performed in a blinded manner (n=4). Statistical significance was determined with Fisher’s Exact Test; \*\**P*=0.0091. (C) p21 expression was determined by western blotting at 24 hours and 48 hours after treatment with THZ1 (100 nM) and JQ1 (5 µM). β-actin was used as a sample control.

### THZ1 and JQ1 induce apoptosis in CSCC cells

Since treatment with THZ1 and JQ1 reduced CSCC cell growth and viability, and RNA-seq analysis revealed enrichment of genes associated with GO term *Apoptosis*, the effects of these inhibitors on apoptosis were further investigated by assessing caspase 3/7 activity (Fig 6A, B) and DNA fragmentation (Fig 6C, D). Treatment with either THZ1 or JQ1 significantly increased caspase-3/7 activity in CSCC cells (Fig 6A, B). In addition, both inhibitors increased the number of TUNEL-positive apoptotic CSCC cells (Fig 6C, D; S16 Fig). A statistically significant increase in the number of TUNEL-positive cells was noted following JQ1 treatment (*P*=0.044) (Fig 6C, D). These findings indicate that inhibition of SE-associated cofactors promotes apoptosis in CSCC cells.

**Fig 6.**
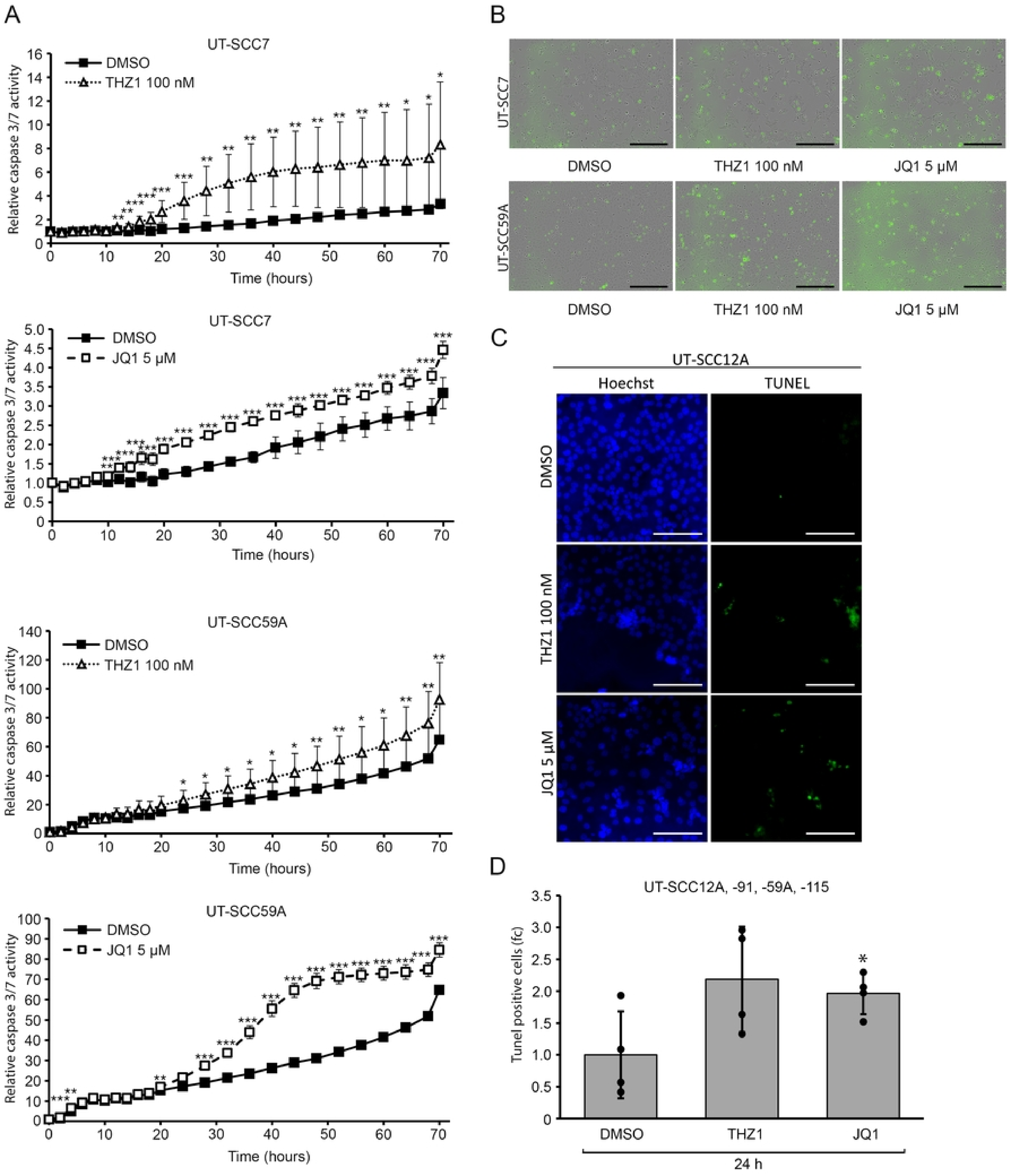
THZ1 and JQ1 induce apoptosis in CSCC cells. (A, B) CSCC cells were treated with THZ1 (100 nM) or JQ1 (5 µM). Apoptotic signaling was monitored using the Incucyte® Caspase-3/7 Green Dye for Apoptosis. The graphs show integrated fluorescence intensity normalized to cell confluence (n=7-8). Data are expressed as mean ± SD. Statistical significance was determined with two-tailed unpaired Student’s t-test; \**P* < 0.05; \*\**P* < 0.01, \*\*\**P* < 0.001. (B) Representative images of apoptotic cells are shown. Scale bar=400 µm. (C) Apoptotic cells were detected with TUNEL staining, and the relative number of TUNEL-positive cells was counted (n=4, \**P*=0.044). (D) Representative images of TUNEL-stained UT-SCC12A cells are shown. Scale bar=100 µm.

## Discussion

SEs are large genomic regulatory regions composed of clusters of enhancers that drive high levels of gene transcription [9]. In cancer, aberrant SEs can form in proximity to proto-oncogenes, leading to their transcriptional activation and promoting cancer cell proliferation, survival, and tumor progression [9]. SEs are characterized by dense occupancy of transcriptional regulators, including transcription factors, Mediator complexes, RNA polymerase II, and the histone acetyltransferases p300 and CBP, as well as enrichment of specific histone modifications [35]. Notably, BRD4 and CDK7 are key components of the transcriptional machinery and are highly enriched at SE-associated transcriptional complexes, making them attractive therapeutic targets in cancer [8,36,37]. Accordingly, pharmacological inhibition of SE-associated transcriptional regulators has emerged as a promising therapeutic strategy and is being actively investigated for the treatment of advanced solid tumors [38]. CSCC exhibits one of the highest mutational burdens among human malignancies, primarily due to cumulative DNA damage induced by UV radiation [4–7,39–41]. Inactivation of TP53, is a key early event in CSCC tumorigenesis, facilitating the accumulation of additional genetic alterations during tumor progression [5,6,42]. Importantly, cancer-associated mutations can alter enhancer activity and disrupt SE regulation, thereby linking genomic alterations to aberrant transcriptional programs that drive tumor development [10]. Together, these observations suggest that SEs may play an important role in the progression of CSCC.

We utilized the well-characterized small molecule inhibitors THZ1 and JQ1, which selectively target the SE-associated cofactors CDK7 and BRD4, respectively [36,37]. THZ1 covalently inhibits CDK7 kinase activity, thereby suppressing cell-cycle progression and SE-dependent transcription [13–15]. JQ1, in turn, prevents BRD4 from binding to acetylated histones, disrupting SE-driven transcriptional complexes and consequently attenuating SE-driven transcription [32,43,44]. Because both compounds interfere with the expression of SE-regulated genes, they are commonly referred to as SE inhibitors [8,15,44]. Previous evidence supporting SE-mediated transcriptional regulation in CSCC was provided by studies of lncRNA *SERLOC*, whose expression was markedly reduced following treatment with THZ1 or JQ1 [31], suggesting a functional role for SEs in CSCC pathogenesis. In the present study, we demonstrate that CSCC cells express the SE-associated proteins BRD4 and CDK7 both *in vivo* and in culture, with nuclear localization consistent with their established roles in transcriptional regulation. Furthermore, we show that THZ1 and JQ1 effectively modulate transcriptional activity in CSCC cells, as demonstrated by markedly reduced phosphorylation of RNA polymerase II at serine 2, serine 5, and serine 7 residues following treatment with these compounds. These findings confirm the biological activity of both inhibitors in CSCC cells and support their ability to suppress SE-associated transcriptional processes.

Previous studies have demonstrated that inhibition of BRD4 and CDK7 suppresses cell growth in various cancer types [45,46]. BRD4 has been implicated in hepatocellular carcinoma [47] and gastric cancer [48], whereas CDK7 has been associated with pathogenesis of oral SCC [49], and breast cancer [37]. Based on these findings, we investigated the roles of BRD4 and CDK7 in CSCC cell growth. Our results demonstrate that THZ1 and JQ1 selectively suppress the growth and viability of CSCC cells, also in 3D conditions, while exhibiting no cytotoxic effects on normal epidermal keratinocytes suggesting selective activity of the inhibitors against transformed keratinocytes. Given that THZ1 and JQ1 did not affect the viability of normal epidermal keratinocytes expressing wild-type p53 but significantly reduced the viability of CSCC cell lines harboring mutant p53 [42], we further investigated whether the sensitivity to these inhibitors was associated with p53 mutation status. To address this, we examined immortalized HaCaT keratinocytes harboring mutant p53 [42], and their Ha-ras-transformed derivatives A5 and II-4, representing benign and invasive stages of CSCC progression, respectively. Interestingly, THZ1 and JQ1 significantly reduced the viability of not only the Ha-ras-transformed A5 and II-4 cells and their parental HaCaT cells harboring mutant p53. These findings are consistent with previous studies implicating the mutant p53-BRD4/CDK axis in tumor progression. Specifically, mutant p53 has been shown to promote BRD4-dependent tumor progression and metastasis, whereas CDK7 inhibition suppresses the growth of p53-mutant SCC models [50,51]. Collectively, these findings suggest that the antitumor effects of THZ1 and JQ1 may be associated, at least in part, with to increased sensitivity of p53-mutant keratinocytes and CSCC cells to disruption of SE-associated transcriptional regulatory mechanisms.

To gain further insight into the molecular mechanisms underlying the activity of THZ1 and JQ1, RNA-seq analysis was performed on CSCC cell lines treated with these inhibitors. Gene set enrichment analysis revealed significant enrichment of several KEGG pathways and GO terms associated with cell growth, proliferation, and survival. Interestingly these pathways included several genes previously implicated in CSCC progression, such as *MAPK3* (ERK1), *MAPK13* (p38δ) and *MMP1*, *MMP2*, and *MMP13* [29,52–55]. Mapping of SEs together with histone acetylation analysis, confirmed the presence of previously identified SE regions and provided evidence of their potential regulatory activity. Notably, MMP13 was among the most significantly downregulated protein-coding genes following treatment with both inhibitors. Further analysis of mRNA expression demonstrated that inhibition of SE-associated cofactors rapidly downregulated *MAPK13*, *MMP1*, *MMP2*, and *MMP13* in CSCC cells. Consistent with these findings, treatment with THZ1 and JQ1 reduced the protein levels of ERK1, p38δ, MMP-1, MMP-2, and MMP-13 in CSCC cells. These proteins have established roles in CSCC progression and tumor invasion [29,33,53,55]. MMP-13, in particular has been identified as a key regulator of CSCC growth and invasion and its expression has been shown to be regulated by both p53- and p38-dependent signaling pathways [29,51,56,57]. Collectively these findings suggest that inhibition of SE-associated cofactors suppresses key signaling networks and proteolytic pathways involved in CSCC progression.

Consistent with the observed reduction in CSCC cell growth following treatment with SE-associated cofactor inhibitors, gene enrichment analysis identified apoptosis- and senescence-related pathways among the most significantly enriched biological processes and KEGG pathways. In the present study, we demonstrate that inhibition of BRD4 and CDK7 induces apoptosis in CSCC cells, as evidenced by increased caspase-3/7 activity and DNA fragmentation. Furthermore, inhibition of these SE cofactors resulted in elevated p21 expression and increased β-galactosidase activity, indicating the induction of cellular senescence in CSCC cells. These findings are consistent with previous studies demonstrating that BRD4 depletion induces apoptosis in glioblastoma [58] and breast cancer cells [45], whereas CDK7 inhibition by THZ1 promotes apoptosis in p53-mutant HNSCC cells [51]. Furthermore, BRD4 has been shown to promote cancer cell proliferation by regulating cellular senescence through the E2F/miR-106b-5p/p21 signaling axis [59], while CDK7 inhibition can induce irreversible cell-cycle arrest associated with a senescent phenotype [60]. Cellular senescence characterized by stable cell-cycle arrest, during which cells remain metabolically active but lose their proliferative capacity, thereby serving as a tumor-suppressive mechanism that limits the proliferation of damaged cells [61,62]. Collectively, our findings suggest that inhibition of SE-associated cofactors suppresses CSCC cell growth at least in part by promoting apoptosis and cellular senescence. These effects may be involved in the modulation of the ERK1/2 and p38 signaling pathways, which were downregulated following treatment with THZ1 and JQ1.

Surgical excision remains the primary treatment for CSCC; however its effectiveness is limited in patients with locally advanced or metastatic disease. Therefore, there is a pressing need for effective and targeted therapeutic approaches, particularly for mCSCC. Emerging evidence has identified BRD4 and CDK7 as promising therapeutic targets with considerable translational and clinical potential [11,63]. Notably, several inhibitors targeting BRD4 and CDK7 have advanced to clinical evaluation in patients with solid tumors [63,64]. Our findings suggest that BRD4 and CDK7 represent potential therapeutic targets for locally advanced and metastatic CSCC. Specifically, we provide *in vitro* proof-of-concept evidence that pharmacological inhibition of BRD4 and CDK7 suppresses CSCC cell growth by inducting apoptosis and cellular senescence. These findings support the therapeutic potential of targeting SE-associated cofactors, although further *in vivo* validation is needed to establish their antitumor efficacy. Additional preclinical studies are warranted to evaluate the efficacy, safety, and feasibility of BRD4 and CDK7 inhibition as a potential therapeutic strategy for patients with unresectable or metastatic CSCC.

## Data Availability

RNA-seq data from CSCC cell lines treated with THZ1 and JQ1 have been deposited in the GEO database with the accession code GSE349510. Access to the RNA-seq data is provided below. The data will be publicly accessible after the manuscript has been accepted for publication. To review GEO accession GSE349510: Go to https://www.ncbi.nlm.nih.gov/geo/query/acc.cgi?acc=GSE349510 and enter token crolwkoiltojlmz into the box.

## Conflict of interest statement

The authors declare no conflict of interest.

## Authors’ contributions

Conception and design: JH, VMK, LN; Methodology: JH, PR, LN; Acquisition of data: JH, PR, LN; Analysis and interpretation of data: JH, PR, VMK, LN; Writing, review, and revision of the manuscript: JH, PR, VMK, LN; Study supervision: PR, VMK, LN; Acquisition of funding: VMK, LN.

## Acknowledgements

We thank Johanna Markola for expert technical assistance, Sinikka Collanus at the Histology Core of the Institute of Biomedicine at the University of Turku; the Bioinformatics Unit of Finnish Functional Genomics Centre for bioinformatics analysis and the gene expression profiling data analysis. The Unit is supported by the University of Turku, Åbo Akademi University, and Biocenter Finland. The research was supported by Research Council of Finland (Grant 363211), Sigrid Jusélius Foundation, Cancer Foundation of Finland, Turku University Hospital (VTR Grant 13336), iCANDOC Doctoral Education Pilot and personal grants from the Cancer Foundation of Southwest Finland (LN, PR, JH); Finnish Dermatological Society (PR, JH); Finnish Cultural Foundation (PR) and Turku University Foundation (LN). JH is a doctoral candidate in the Doctoral Programme in Clinical Research at the University of Turku and in the iCANDOC doctoral education pilot.

## Declaration of generative AI and AI-assisted technologies in the writing process

During the preparation of this work the authors used Microsoft Copilot in order to revise the language of some paragraphs during the final editing the manuscript. After using this tool/service, the authors reviewed and edited the content as needed and take full responsibility for the content of the publication.

## Supporting information

**S1 Fig BRD4 and CDK7 are expressed by CSCC cells and RNA polymerase II serine phosphorylation is inhibited by THZ1 and JQ1.**

CSCC cells (UT-SCC7, −12A, −91, −59A, −111 and −115) were treated with THZ1 (100 nM) or JQ1 (5 µM) for 6, 24, and 48 hours and analyzed by western blotting for the levels of BRD4, CDK7, phosphorylation of RNA polymerase II serine 2 (RNP2pS2), serine 5 (RNP2pS5) and serine 7 (RNP2pS7) and total RNA polymerase II (RNP2). β-actin was used as a sample control.

**S2 Fig THZ1 significantly inhibits CSCC cell growth and viability.**

Growth (A) and viability (B) of non-metastatic (non-mCSCC) CSCC cell lines cultured in monolayer were assessed following treatment with THZ1 using IncuCyte® S3 device (n=4-8) and Cell Counting Kit-8 assay (n=8). Data are expressed as mean ± SD. Statistical significance was determined with two-tailed unpaired Student’s t-test; \**P* < 0.05; \*\**P* < 0.01, \*\*\**P* < 0.001.

**S3 Fig JQ1 significantly inhibits CSCC cell growth and viability.**

Growth (A) and viability (B) of non-metastatic (non-mCSCC) CSCC cell lines cultured in monolayer were assessed following treatment with JQ1 using IncuCyte® S3 device and Cell Counting Kit-8 assay, (n=4-8). Data are expressed as mean ± SD. Statistical significance was determined with two-tailed unpaired Student’s t-test; \**P* < 0.05; \*\**P* < 0.01, \*\*\**P* < 0.001.

**S4 Fig Altered gene expression profile in CSCC cells following treatment with THZ1.** CSCC cell lines (n=8) were treated with THZ1 (100 nM) for 48 hours followed by RNA-sequencing. Gene expression changes (*P* < 0.05, log2 FC 2) are shown for genes enriched in significantly regulated GO terms and KEGG pathways. *MAPK3*, ERK1; *MAPK13*, p38δ; *CDKN1A*, p21.

**S5 Fig Altered gene expression profile in CSCC cells following treatment with JQ1.** CSCC cell lines (n=8) were treated with JQ1 (5 µM) for 48 hours followed by RNA-sequencing. Gene expression changes (*P* < 0.05, log2 FC 2) are shown for genes enriched in significantly regulated GO terms and KEGG pathways. *MAPK3*, ERK1; *MAPK13*, p38δ; *CDKN1A*, p21.

**S6 Fig Interaction analysis of genes enriched in GO terms and KEGG pathways in CSCC cells after treatment with THZ1.**

CSCC cell lines (n=8) were treated with THZ1 (100 nM) for 48 hours followed by RNA-sequencing. A network of genes associated with the terms *Cellular senescence*, *MAPK Signaling pathway*, *p53 Signaling pathway* and *Apoptosis* were constructed by integrating protein–protein functional interaction data from the STRING database.

**S7 Fig Interaction analysis of genes enriched in GO terms and KEGG pathways in CSCC cells after treatment with JQ1.**

CSCC cell lines (n=8) were treated with JQ1 (5 µM) for 48 hours followed by RNA-sequencing. A network of genes associated with the terms *Cellular senescence*, *MAPK Signaling pathway*, *Apoptosis*, *p53 Signaling pathway* and *Collagen degradation* were constructed by integrating protein–protein functional interaction data from the STRING database.

**S8 Fig THZ1 and JQ1 decrease *MMP1* mRNA expression in CSCC cell lines.**

*MMP1* mRNA levels in patient-derived CSCC cell lines UT-SCC12A (A), UT-SCC111 (B) and UT-SCC118 (C) were determined by qRT-PCR following treatment with THZ1 (100 nM) and JQ1 (5 µM) for 6 and 48 hours (n=2–3). Data are expressed as mean ± SD. Statistical significance was determined using two-tailed unpaired Student’s t-test; \**P* < 0.05; \*\**P* < 0.01, \*\*\**P* < 0.001.

**S9 Fig THZ1 and JQ1 decrease *MMP2* mRNA expression in CSCC cell lines.**

*MMP2* mRNA levels in patient-derived CSCC cell lines UT-SCC12A (A), UT-SCC111 (B) and UT-SCC118 (C) were determined by qRT-PCR following treatment with THZ1 (100 nM) and JQ1 (5 µM) for 6 and 48 hours (n=2–3). Data are expressed as mean ± SD. Statistical significance was determined using two-tailed unpaired Student’s t-test; \**P* < 0.05; \*\**P* < 0.01, \*\*\**P* < 0.001.

**S10 Fig THZ1 and JQ1 decrease *MMP13* mRNA expression in CSCC cell lines.**

*MMP13* mRNA levels in patient-derived CSCC cell lines UT-SCC59A (A), and UT-SCC118 (B) were determined by qRT-PCR following treatment with THZ1 (100 nM) and JQ1 (5 µM) for 6 and 48 hours (n=2–3). Data are expressed as mean ± SD. Statistical significance was determined using two-tailed unpaired Student’s t-test; \**P* < 0.05; \*\**P* < 0.01, \*\*\**P* < 0.001.

**S11 Fig THZ1 and JQ1 decrease p38δ mRNA expression in CSCC cells.**

p38δ mRNA levels in patient-derived CSCC cell line UT-SCC59A were determined by qRT-PCR following treatment with THZ1 (100 nM) and JQ1 (5 µM) for 6 and 48 hours (n=2–3. Data are expressed as mean ± SD. Statistical significance was determined using two-tailed unpaired Student’s t-test; \*\*\**P* < 0.001.

**S12 Fig THZ1 and JQ1 decrease the expression of matrix metalloproteinases in CSCC lines cells at protein level.**

Patient-derived CSCC cell lines UT-SCC7, UT-SCC59A, and UT-SCC115 were treated with THZ1 (100 nM) and JQ1 (5 µM) for 24 hours (A) and 48 hours (B). The levels of MMP-1, MMP-2 and MMP-13 in conditioned media were determined by western blotting. TIMP-1 was used as a sample control.

**S13 Fig THZ1 and JQ1 decrease the activity and expression of cell growth-related signaling molecules in patient-derived CSCC lines cells at protein level.**

The expression and phosphorylation of signaling molecules in CSCC cell lysates were determined at 24 hours and 48 hours after treatment with THZ1 (100 nM) and JQ1 (5 µM) by western blotting. β-actin was used as a sample control.

**S14 Fig SEs are associated with the genomic regions of *MMP2*, *MAPK3*, *MAPK13*, *MMP1*, and *MMP13*.**

The dbSUPER database was used to identify SE regions associated with (A) the MMP gene locus containing *MMP1* and *MMP13*, (B) *MMP2*, (C) *MAPK3*, and (D) *MAPK13*. H3K27ac ChIP-seq data from CSCC (GSM5113884) were obtained from the GEO database. Histone H3K27 acetylation patterns at the selected genomic regions were examined using the NCBI Genome Data Viewer with the human reference genome assembly GRCh38.

**S15 Fig THZ1 and JQ1 induce cellular senescence in CSCC cells.**

CSCC cells (UT-SCC7) were treated with THZ1 (100 nM) and JQ1 (5 µM) for 48 hours followed by β-galactosidase staining. (A) Representative images after β-galactosidase staining are shown (scale bar=450 µm). (B) Semiquantitative analysis of staining was made in a blinded manner (n=4).

**S16 Fig THZ1 and JQ1 induce apoptosis in CSCC cells.**

CSCC cells were treated with THZ1 (100 nM) and JQ1 (5 µM) for 6 hours. Apoptotic cells were detected with TUNEL staining, and the relative number of TUNEL-positive cells was counted (n=3). Data are expressed as mean ± SD. Statistical significance was determined with two-tailed unpaired Student’s t-test; \**P* < 0.05.

**S1 Table Comparison of expression levels of BRD4 and CDK7 in invasive CSCC, CSCC *in situ* and actinic keratosis versus normal skin *in vivo*.**

The analysis was conducted using GEO2R on NCBI Gene Expression Omnibus. Results are presented as logarithmic fold change (FC log2).

**S1 File Original, uncropped Western blot images correspond to Fig 1C, 4G, 4H, 5C, S1, S12 and S13.**

## Abbreviations

SE: super enhancer
BRD4: bromodomain-containing protein 4
CDK7: cyclin-dependent kinase 7
RNP2: RNA polymerase II
CSCC: cutaneous squamous cell carcinoma
CSCCIS: CSCC in situ
AK: actinic keratosis
mCSCC: metastatic CSCC
RNA-seq: RNA-sequencing
qRT-PCR: quantitative real-time PCR
UV: ultraviolet

## Notes

### Competing Interest Statement

The authors have declared no competing interest.

## References

1. Winge MCG, Kellman LN, Guo K, Tang JY, Swetter SM, Aasi SZ, el al. Advances in cutaneous squamous cell carcinoma. Nat Rev Cancer. 2023;23(7):430–449. doi: 10.1038/s41568-023-00583-5.

2. Knuutila JS, Riihilä P, Kurki S, Nissinen L, Kähäri VM. Risk factors and prognosis for metastatic cutaneous squamous cell carcinoma: a cohort study. Acta Derm Venereol. 2020;100(16):adv00266. doi: 10.2340/00015555-3628.

3. Venables ZC, Autier P, Nijsten T, Wong KF, Langan SM, Rous B, et al. Nationwide incidence of metastatic cutaneous squamous cell carcinoma in England. JAMA Dermatol. 2019;155(3):298–306. doi: 10.1001/jamadermatol.2018.4219.

4. Li YY, Hanna GJ, Laga AC, Haddad RI, Lorch JH, Hammerman PS. Genomic analysis of metastatic cutaneous squamous cell carcinoma. Clin Cancer Res. 2015;21(6):1447–56. doi: 10.1158/1078-0432.CCR-14-1773.

5. Pickering CR, Zhou JH, Lee JJ, Drummond JA, Peng SA, Saade RE, et al. Mutational landscape of aggressive cutaneous squamous cell carcinoma. Clin Cancer Res. 2014;20(24):6582–92. doi: 10.1158/1078-0432.CCR-14-1768.

6. South AP, Purdie KJ, Watt SA, Haldenby S, den Breems N, Dimon M, et al. NOTCH1 mutations occur early during cutaneous squamous cell carcinogenesis. J Invest Dermatol. 2014;134(10):2630–2638. doi: 10.1038/jid.2014.154.

7. Tandukar B, Deivendran D, Chen L, Bandari AK, Cruz-Pacheco N, Sharma H, et al. Genetic evolution of keratinocytes to cutaneous squamous cell carcinoma. Nat Commun. 2025;16(1):10663. doi: 10.1038/s41467-025-65687-y.

8. Cai H, Liang J, Jiang Y, Wang Z, Li H, Wang W, et al. KLF7 regulates super-enhancer-driven IGF2BP2 overexpression to promote the progression of head and neck squamous cell carcinoma. J Exp Clin Cancer Res. 2024;43(1):69. doi: 10.1186/s13046-024-02996-y.

9. Guo C, Dai W, Li J, Zhou X, Yang J, Xie F, et al. Super-enhancer landscape regulated by CDK12 drives retinoblastoma progression. Br J Cancer. 2026;135(9):1402–1416. doi: 10.1038/s41416-026-03563-2.

10. Sur I, Taipale J. The role of enhancers in cancer. Nat Rev Cancer. 2016;16(8):483–93. doi: 10.1038/nrc.2016.62.

11. Wu SY, Chiang CM. BRD4: From molecular understanding to therapeutics development. Mol Cell. 2026;86(17):3367–3393. doi: 10.1016/j.molcel.2026.07.004.

12. Devaiah BN, Lewis BA, Cherman N, Hewitt MC, Albrecht BK, Robey PG, et al. BRD4 is an atypical kinase that phosphorylates serine2 of the RNA polymerase II carboxy-terminal domain. Proc Natl Acad Sci U S A. 2012;109(18):6927–32. doi: 10.1073/pnas.1120422109.

13. Chipumuro E, Marco E, Christensen CL, Kwiatkowski N, Zhang T, Hatheway CM, et al. CDK7 inhibition suppresses super-enhancer-linked oncogenic transcription in MYCN-driven cancer. Cell. 2014;159(5):1126–1139. doi: 10.1016/j.cell.2014.10.024.

14. Kwiatkowski N, Zhang T, Rahl PB, Abraham BJ, Reddy J, Ficarro SB, et al. Targeting transcription regulation in cancer with a covalent CDK7 inhibitor. Nature. 2014;511(7511):616–20. doi: 10.1038/nature13393.

15. Wei Y, Li C, Bian H, Qian W, Jin K, Xu T, et al. Targeting CDK7 suppresses super enhancer-linked inflammatory genes and alleviates CAR T cell-induced cytokine release syndrome. Mol Cancer. 2021;20(1):5. doi: 10.1186/s12943-020-01301-7.

16. Farshchian M, Nissinen L, Grénman R, Kähäri VM. Dasatinib promotes apoptosis of cutaneous squamous carcinoma cells by regulating activation of ERK1/2. Exp Dermatol. 2017;26(1):89–92. doi: 10.1111/exd.13109.

17. Nissinen L, Haalisto J, Riihilä P, Piipponen M, Kähäri VM. Clustering of RNA co-expression network identifies novel long non-coding RNA biomarkers in squamous cell carcinoma. Sci Rep. 2024;14(1):16864. doi: 10.1038/s41598-024-67808-x.

18. Boukamp P, Stanbridge EJ, Foo DY, Cerutti PA, Fusenig NE. c-Ha-ras oncogene expression in immortalized human keratinocytes (HaCaT) alters growth potential in vivo but lacks correlation with malignancy. Cancer Res. 1990;50(9):2840–7.

19. Mueller MM, Peter W, Mappes M, Huelsen A, Steinbauer H, Boukamp P, et al. Tumor progression of skin carcinoma cells in vivo promoted by clonal selection, mutagenesis, and autocrine growth regulation by granulocyte colony-stimulating factor and granulocyte-macrophage colony-stimulating factor. Am J Pathol. 2001;159(4):1567–79. doi: 10.1016/S0002-9440(10)62541-2.

20. Riihilä P, Viiklepp K, Nissinen L, Farshchian M, Kallajoki M, Kivisaari A, et al. Tumour-cell-derived complement components C1r and C1s promote growth of cutaneous squamous cell carcinoma. Br J Dermatol. 2020;182(3):658–670. doi: 10.1111/bjd.18095.

21. Das Mahapatra K, Pasquali L, Søndergaard JN, Lapins J, Nemeth IB, Baltás E, et al. A comprehensive analysis of coding and non-coding transcriptomic changes in cutaneous squamous cell carcinoma. Sci Rep. 2020;10(1):3637. doi: 10.1038/s41598-020-59660-6.

22. Mitsui H, Suárez-Fariñas M, Gulati N, Shah KR, Cannizzaro MV, Coats I, et al. Gene expression profiling of the leading edge of cutaneous squamous cell carcinoma: IL-24-driven MMP-7. J Invest Dermatol. 2014;134(5):1418–1427. doi: 10.1038/jid.2013.494.

23. Zou DD, Sun YZ, Li XJ, Wu WJ, Xu D, He YT, et al. Single-cell sequencing highlights heterogeneity and malignant progression in actinic keratosis and cutaneous squamous cell carcinoma. Elife. 2023;12:e85270. doi: 10.7554/eLife.85270.

24. Hao Y, Stuart T, Kowalski MH, Choudhary S, Hoffman P, Hartman A, et al. Dictionary learning for integrative, multimodal and scalable single-cell analysis. Nat Biotechnol. 2024;42(2):293–304. doi: 10.1038/s41587-023-01767-y.

25. Kallio MA, Tuimala JT, Hupponen T, Klemelä P, Gentile M, Scheinin I, et al. Chipster: user-friendly analysis software for microarray and other high-throughput data. BMC Genomics. 2011;12:507. doi: 10.1186/1471-2164-12-507.

26. Aran D, Looney AP, Liu L, Wu E, Fong V, Hsu A, et al. Reference-based analysis of lung single-cell sequencing reveals a transitional profibrotic macrophage. Nat Immunol. 2019;20(2):163–172. doi: 10.1038/s41590-018-0276-y.

27. Kanehisa M, Furumichi M, Sato Y, Matsuura Y, Ishiguro-Watanabe M. KEGG: biological systems database as a model of the real world. Nucleic Acids Res. 2025;53(D1):D672–D677. doi: 10.1093/nar/gkae909.

28. Stokes A, Joutsa J, Ala-Aho R, Pitchers M, Pennington CJ, Martin C, et al. Expression profiles and clinical correlations of degradome components in the tumor microenvironment of head and neck squamous cell carcinoma. Clin Cancer Res. 2010;16(7):2022–35. doi: 10.1158/1078-0432.CCR-09-2525.

29. Junttila MR, Ala-Aho R, Jokilehto T, Peltonen J, Kallajoki M, Grenman R, et al. p38alpha and p38delta mitogen-activated protein kinase isoforms regulate invasion and growth of head and neck squamous carcinoma cells. Oncogene. 2007;26(36):5267–79. doi: 10.1038/sj.onc.1210332.

30. Khan A, Zhang X. dbSUPER: a database of super-enhancers in mouse and human genome. Nucleic Acids Res. 2016;44(D1):D164–71. doi: 10.1093/nar/gkv1002.

31. Piipponen M, Riihilä P, Knuutila JS, Kallajoki M, Kähäri VM, Nissinen L. Super enhancer-regulated LINC00094 (SERLOC) upregulates the expression of MMP-1 and MMP-13 and promotes invasion of cutaneous squamous cell carcinoma. Cancers (Basel). 2022;14(16):3980. doi: 10.3390/cancers14163980.

32. Durbin AD, Zimmerman MW, Dharia NV, Abraham BJ, Iniguez AB, Weichert-Leahey N, et al. Selective gene dependencies in MYCN-amplified neuroblastoma include the core transcriptional regulatory circuitry. Nat Genet. 2018;50(9):1240–1246. doi: 10.1038/s41588-018-0191-z.

33. Riihilä P, Nissinen L, Kähäri VM. Matrix metalloproteinases in keratinocyte carcinomas. Exp Dermatol. 2021;30(1):50–61. doi: 10.1111/exd.14183.

34. Ujfaludi Z, Tuzesi A, Majoros H, Rothler B, Pankotai T, Boros IM. Coordinated activation of a cluster of MMP genes in response to UVB radiation. Sci Rep. 2018;8(1):2660. doi: 10.1038/s41598-018-20999-6.

35. Hnisz D, Abraham BJ, Lee TI, Lau A, Saint-André V, Sigova AA, et al. Super-enhancers in the control of cell identity and disease. Cell. 2013;155(4):934–47. doi: 10.1016/j.cell.2013.09.053.

36. Shi J, Vakoc CR. The mechanisms behind the therapeutic activity of BET bromodomain inhibition. Mol Cell. 2014;54(5):728–36. doi: 10.1016/j.molcel.2014.05.016.

37. Wang Y, Zhang T, Kwiatkowski N, Abraham BJ, Lee TI, Xie S, et al. CDK7-dependent transcriptional addiction in triple-negative breast cancer. Cell. 2015;163(1):174–86. doi: 10.1016/j.cell.2015.08.063.

38. Li CL, Yao ZY, Sun A, Cao JY, Wang ZS. Targeting super-enhancers in liver cancer: from pathogenic mechanisms to clinical applications. Front Pharmacol. 2025;16:1589455. doi: 10.3389/fphar.2025.1589455.

39. Cho RJ, Alexandrov LB, den Breems NY, Atanasova VS, Farshchian M, Purdom E, et al. APOBEC mutation drives early-onset squamous cell carcinomas in recessive dystrophic epidermolysis bullosa. Sci Transl Med. 2018;10(455):eaas9668. doi: 10.1126/scitranslmed.aas9668.

40. Durinck S, Ho C, Wang NJ, Liao W, Jakkula LR, Collisson EA, et al. Temporal dissection of tumorigenesis in primary cancers. Cancer Discov. 2011;1(2):137–43. doi: 10.1158/2159-8290.CD-11-0028.

41. Lefort K, Mandinova A, Ostano P, Kolev V, Calpini V, Kolfschoten I, et al. Notch1 is a p53 target gene involved in human keratinocyte tumor suppression through negative regulation of ROCK1/2 and MRCKalpha kinases. Genes Dev. 2007;21(5):562–77. doi: 10.1101/gad.1484707.

42. Piipponen M, Riihilä P, Nissinen L, Kähäri VM. The role of p53 in progression of cutaneous squamous cell carcinoma. Cancers (Basel). 2021;13(18):4507. doi: 10.3390/cancers13184507.

43. Bhagwat AS, Roe JS, Mok BYL, Hohmann AF, Shi J, Vakoc CR. BET Bromodomain Inhibition Releases the Mediator Complex from Select cis-Regulatory Elements. Cell Rep. 2016;15(3):519–530. doi: 10.1016/j.celrep.2016.03.054.

44. Lovén J, Hoke HA, Lin CY, Lau A, Orlando DA, Vakoc CR, et al. Selective inhibition of tumor oncogenes by disruption of super-enhancers. Cell. 2013;153(2):320–34. doi: 10.1016/j.cell.2013.03.036.

45. Chen B, Wu L, Zhang L, Liu M, Zheng J, Wang G, et al. Discovery of ZJC-11 as a novel selective CDK7 inhibitor for treating triple-negative breast cancer by inducing cell senescence. J Med Chem. 2026;69(15):18364–18385. doi: 10.1021/acs.jmedchem.6c00771.

46. Cheng Z, Zou Z, Xin M, Wu S, Lu G, Du Z, et al. Identification of 3-arylquinoxalin-2(1H)-one derivatives targeting BRD4 BD1 as efficient anticancer agents. Eur J Med Chem. 2026;317:119109. doi: 10.1016/j.ejmech.2026.119109.

47. Zhang P, Dong Z, Cai J, Zhang C, Shen Z, Ke A, et al. BRD4 promotes tumor growth and epithelial-mesenchymal transition in hepatocellular carcinoma. Int J Immunopathol Pharmacol. 2015;28(1):36–44. doi: 10.1177/0394632015572070.

48. Liao XL, Song XH, Cai H, Niu L, Mao Y, Pan Y, et al. Targeting BRD4 in gastric cancer: promoting apoptosis and suppressing tumor progression. Front Pharmacol. 2026;17:1835830. doi: 10.3389/fphar.2026.

49. Jiang L, Huang R, Wu Y, Diao P, Zhang W, Li J, et al. Overexpression of CDK7 is associated with unfavourable prognosis in oral squamous cell carcinoma. Pathology. 2019;51(1):74–80. doi: 10.1016/j.pathol.2018.10.004.

50. Efe G, Dunbar KJ, Sugiura K, Cunningham K, Carcamo S, Karaiskos S, et al. p53 gain-of- function mutation induces metastasis via BRD4-dependent CSF-1 expression. Cancer Discov. 2023;13(12):2632–2651. doi: 10.1158/2159-8290.CD-23-0601.

51. Ge H, Yao Y, Jiang Y, Wu X, Wang Y. Pharmacological inhibition of CDK7 by THZ1 impairs tumor growth in p53-mutated HNSCC. Oral Dis. 2022;28(3):611–620. doi: 10.1111/odi.13783.

52. Ala-aho R, Ahonen M, George SJ, Heikkilä J, Grénman R, Kallajoki M, et al. Targeted inhibition of human collagenase-3 (MMP-13) expression inhibits squamous cell carcinoma growth in vivo. Oncogene. 2004;23(30):5111–23. doi: 10.1038/sj.onc.1207678.

53. Kivisaari AK, Kallajoki M, Ala-aho R, McGrath JA, Bauer JW, Königová R, et al. Matrix metalloproteinase-7 activates heparin-binding epidermal growth factor-like growth factor in cutaneous squamous cell carcinoma. Br J Dermatol. 2010;163(4):726–35. doi: 10.1111/j.1365-2133.2010.09924.x.

54. Lambert SR, Mladkova N, Gulati A, Hamoudi R, Purdie K, Cerio R, et al. Key differences identified between actinic keratosis and cutaneous squamous cell carcinoma by transcriptome profiling. Br J Cancer. 2014;110(2):520–9. doi: 10.1038/bjc.2013.760.

55. Toriseva M, Ala-aho R, Peltonen S, Peltonen J, Grénman R, Kähäri VM. Keratinocyte growth factor induces gene expression signature associated with suppression of malignant phenotype of cutaneous squamous carcinoma cells. PLOS One. 2012;7(3):e33041. doi: 10.1371/journal.pone.0033041.

56. Ala-aho R, Grénman R, Seth P, Kähäri VM. Adenoviral delivery of p53 gene suppresses expression of collagenase-3 (MMP-13) in squamous carcinoma cells. Oncogene. 2002;21(8):1187–95. doi: 10.1038/sj.onc.1205198.

57. Johansson N, Ala-aho R, Uitto V, Grénman R, Fusenig NE, López-Otín C, et al. Expression of collagenase-3 (MMP-13) and collagenase-1 (MMP-1) by transformed keratinocytes is dependent on the activity of p38 mitogen-activated protein kinase. J Cell Sci. 2000;113(2):227–35. doi: 10.1242/jcs.113.2.227.

58. Sang Y, Cao Y, Li S, Quan Y, Wang S, Zhang D, et al. Restoration of p53 mRNA combined with BRD4 silencing by brain targeted nanocapsules achieves effective combinatorial treatment of glioblastoma. Biomaterials. 2026;327:123785. doi: 10.1016/j.biomaterials.2025.123785.

59. Dong X, Hu X, Chen J, Hu D, Chen LF. BRD4 regulates cellular senescence in gastric cancer cells via E2F/miR-106b/p21 axis. Cell Death Dis. 2018;9(2):203. doi: 10.1038/s41419-017-0181-6.

60. Wilson GA, Vuina K, Sava G, Huard C, Meneguello L, Coulombe-Huntington J, et al. Active growth signaling promotes senescence and cancer cell sensitivity to CDK7 inhibition. Mol Cell. 2023;83(22):4078–4092.e6. doi: 10.1016/j.molcel.2023.10.017.

61. Colucci M, Sarill M, Maddalena M, Valdata A, Troiani M, Massarotti M, et al. Senescence in cancer. Cancer Cell. 2025;43(7):1204–1226. doi: 10.1016/j.ccell.2025.05.015.

62. Lam Y, Gu J, Yin P. Cellular senescence in cancer: unveiling dual roles, tumor microenvironment dynamics and therapeutic innovations (Review). Oncol Lett. 2025;30(6):592. doi: 10.3892/ol.2025.15338.

63. Di Giovanni E, Siino R, Russo A, Galvano A, Bazan V, Incorvaia L, et al. CDK7 as a new therapeutic target in pancreatic and lung cancer: current evidence and future perspectives. Expert Opin Ther Targets. 2025;29(10):703–716. doi: 10.1080/14728222.2025.2570705.

64. Piha-Paul SA, Sachdev JC, Barve M, LoRusso P, Szmulewitz R, Patel SP, et al. First-in-human study of mivebresib (ABBV-075), an oral pan-inhibitor of bromodomain and extra terminal proteins, in patients with relapsed/refractory solid tumors. Clin Cancer Res. 2019;25(21):6309–6319. doi: 10.1158/1078-0432.CCR-19-0578.

